# Event-based machine-learned reduction of biophysically detailed neuron models

**DOI:** 10.64898/2026.11.28.769855

**Authors:** Jiaxing Li, Ryan J. Zerbib, Robert A. McDougal

## Abstract

Biophysically detailed neuron models preserve details that enable insights into neural mechanisms and possible interventions, but this introduces computational costs that make scaling them to large networks where functional outcomes arise impractical. Instead of traditional differential equation-based simulation, we propose a new strategy to help bridge these two competing goals. In our strategy, a bidirectional LSTM (or bidirectional GRU) is trained on biophysical simulation experiments to produce an embedding of recent stimuli and spiking history which is used by a multilayer perceptron (MLP) to predict spike presence and spike times. For biophysical models of moderate complexity or more the machine-learned versions are computed faster on a single CPU core than differential equation-based models and have the option of being run on a GPU. We measured performance and prediction quality on single compartment and multi-compartment Hodgkin-Huxley models as well as more complicated models from the Allen Cell Types Database. Prediction quality was assessed based on individual spikes (F1 > 0.99, MAE of 0.0495 ms on single compartment Hodgkin-Huxley models) as well as on sustained activity, achieving high fidelity on both spike times and interspike interval distribution for most tested models, vastly outperforming a best-fit leaky integrate and fire reduction. This strategy not only offers the potential for enabling larger network models with biophysically realistic spiking neurons but also introduces a new conceptualization for the relationship between neural input and output.

## 1. Introduction

Biophysically detailed neuron models are an essential tool for studying neuronal dynamics across multiple spatial and temporal scales [1–3]. By explicitly modeling membrane potential dynamics and ion channel kinetics, these models provide mechanistic insights into neuronal computation that cannot be directly obtained from simplified neuron models and experiments alone [4–7]. Biophysical models are widely used to investigate neuronal excitability, synaptic integration, and the effects of electrical stimulation under both physiological and pathological conditions across temporal and spatial scales [8–10].

However, the high computational cost of biophysically detailed neuron models remains a major challenge limiting their broader application [11]. <u>S</u>imulating these models requires numerically integrating systems of nonlinear differential equations at fine temporal and spatial resolutions [12,13]. The computational burden becomes increasingly high for morphologically detailed neurons containing hundreds or thousands of compartments, particularly in large-scale network simulations or long-duration simulations where millions of integration steps are required.

Classical reduced models (e.g., leaky integrate-and-fire, adaptive exponential integrate-and-fire, and Izhikevich models [14–16]) approximate neuronal dynamics using simplified mathematical formulations to improve computational efficiency and analytical tractability. However, these simplifications limit their ability to reproduce the complex nonlinear behaviors exhibited by conductance-based neuron models across diverse stimulation conditions [17].

While differential equations models for neurons are typically presented as initial value problems, in practice the recent synaptic events constrain expected spike times [18]. Inspired by this observation, we developed an event-based machine learning framework for reducing biophysically detailed neuron models. Instead of explicitly solving differential equations at every time step, w<u>e</u> use bidirectional recurrent neural networks, implemented with either Bidirectional Long Short-Term Memory (BiLSTM) [19] or Bidirectional Gated Recurrent Unit (BiGRU) [19,20] architectures, to encode recent synaptic event histories. <u>A</u>t each stimuli event, a multi-layer perceptron <u>(MLP)</u> predicts whether or not the cell will generate an action potential, and if so, when. This architecture replaces continuous numerical integration with event-driven inference while preserving the ability to support arbitrary spiking response dynamics. For complex models with moderate stimuli rates, this framework significantly reduced the run time.

We evaluate this machine-learned framework across progressively more complex neuronal representations, beginning with a single-compartment Hodgkin-Huxley neuron, extending to a morphologically detailed multicompartment neuron with spatially distributed synaptic inputs, and finally to biophysical neuron models from the Allen Cell Types Database [6]. The evaluation considered single spike prediction performance and several measures of sustained activity.

## 2. Methods

All computational workflows were implemented in Python 3.10.8. The conductance-based neuronal simulations used for data generation and validation were performed with NEURON 9.0.1 [12,21]. Neural network models were implemented and trained using PyTorch 2.1.2 [22] with CUDA 12.1.1. Trained models were exported to the ONNX format [23] and executed on a single CPU core during event-driven sustained-activity simulations using ONNX Runtime 1.23.2 [24]. Numerical processing and data handling were performed using NumPy 1.24.2 [25], pandas 1.5.3 [26], and SciPy 1.10.1 [27]. The overall architecture of our event-driven framework is illustrated in Fig 1.

**Fig 1.**
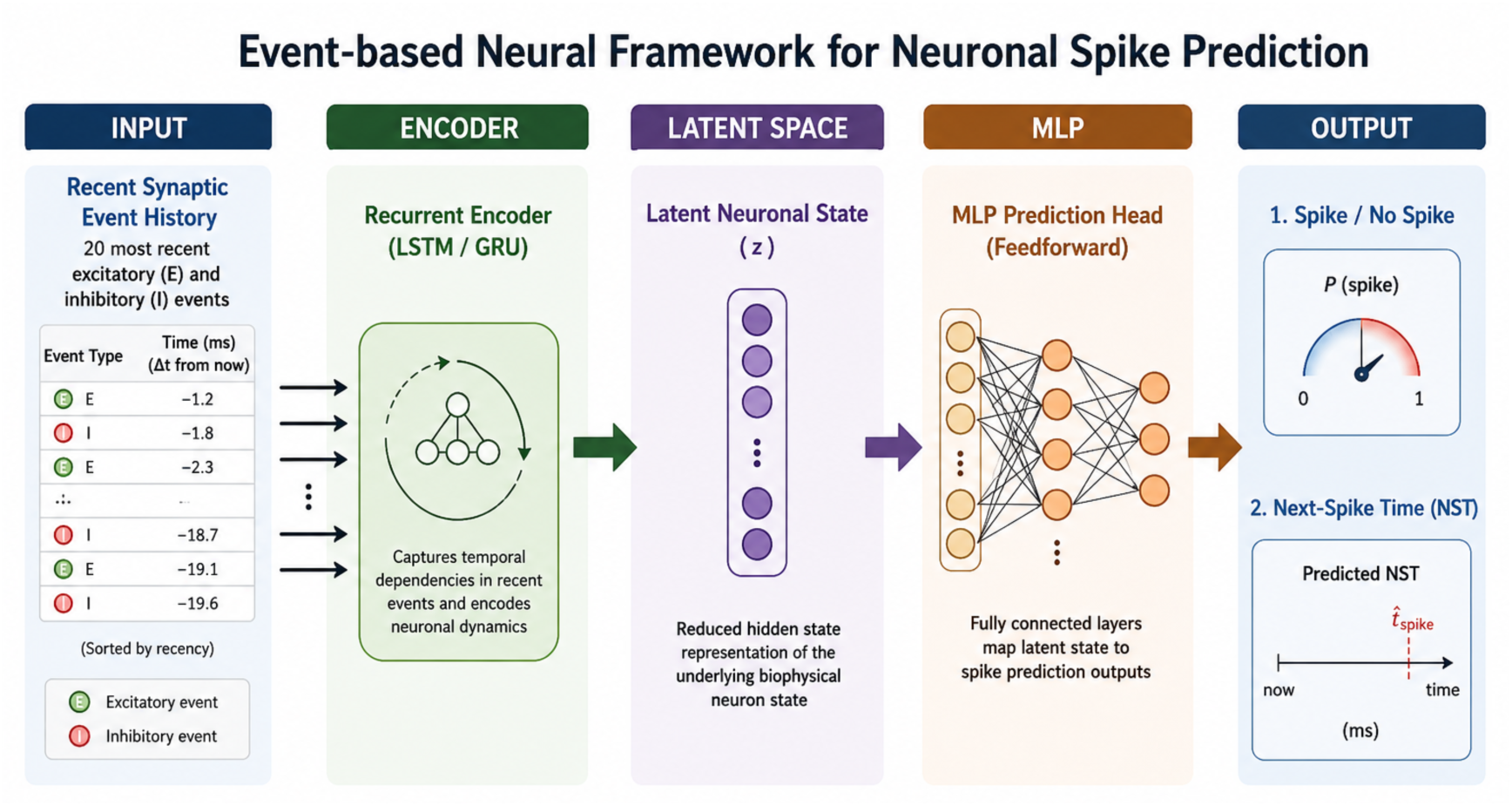
Schematic overview of the event-based deep learning framework for biophysical neuronal spike and state prediction. This end-to-end architecture predicts instantaneous spike emission likelihood and next-spike timing (NST) directly from sparse synaptic event histories without numerically integrating membrane differential equations. The model receives a sparse time-series vector of the *n* most recent excitatory and inhibitory synaptic events parameterized by their arrival time offsets relative to the current time, which is then processed by a recurrent encoder (BiLSTM or BiGRU) to capture non-linear temporal integration dynamics and compress the input history into a continuous latent state vector that serves as a functional surrogate for somatic membrane potential and ion-channel gating variables. This latent representation is subsequently passed through two multi-layer perceptrons (MLP) prediction featuring dual output layers that simultaneously perform probabilistic classification of forward spike emission and continuous regression of sub-millisecond next-spike timing.

### 2.1 Biophysical neuron models ground truth

The initial training and test dataset was generated using a Hodgkin-Huxley (HH) single compartment neuron model implemented in NEURON. The membrane potential was governed by the balance between capacitive, ionic, and synaptic currents,

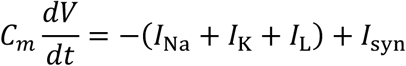

where *C_m_* is the membrane capacitance, *V* is the membrane potential, and *I*_Na_, *I*_K_, and *I*_L_ represent sodium, potassium, and leak voltage-dependent currents, determined by their corresponding conductances, reversal potentials, and channel-gating variables.

Synaptic inputs were modeled as excitatory and inhibitory conductance events using NEURON’s Exp2Syn mechanism, which follows a bi-exponential time course with a rapid rise and slower decay (time constants used are listed in Table 1). Spike occurrence and timing were recorded from the Hodgkin-Huxley simulations using NEURON’s default timestep of 0.025 ms to generate ground-truth labels for model training and evaluation. Importantly, during ML inference, membrane voltage, channel-gating variables, ionic currents, and other internal states were not provided to the surrogate model.

**Table 1.**
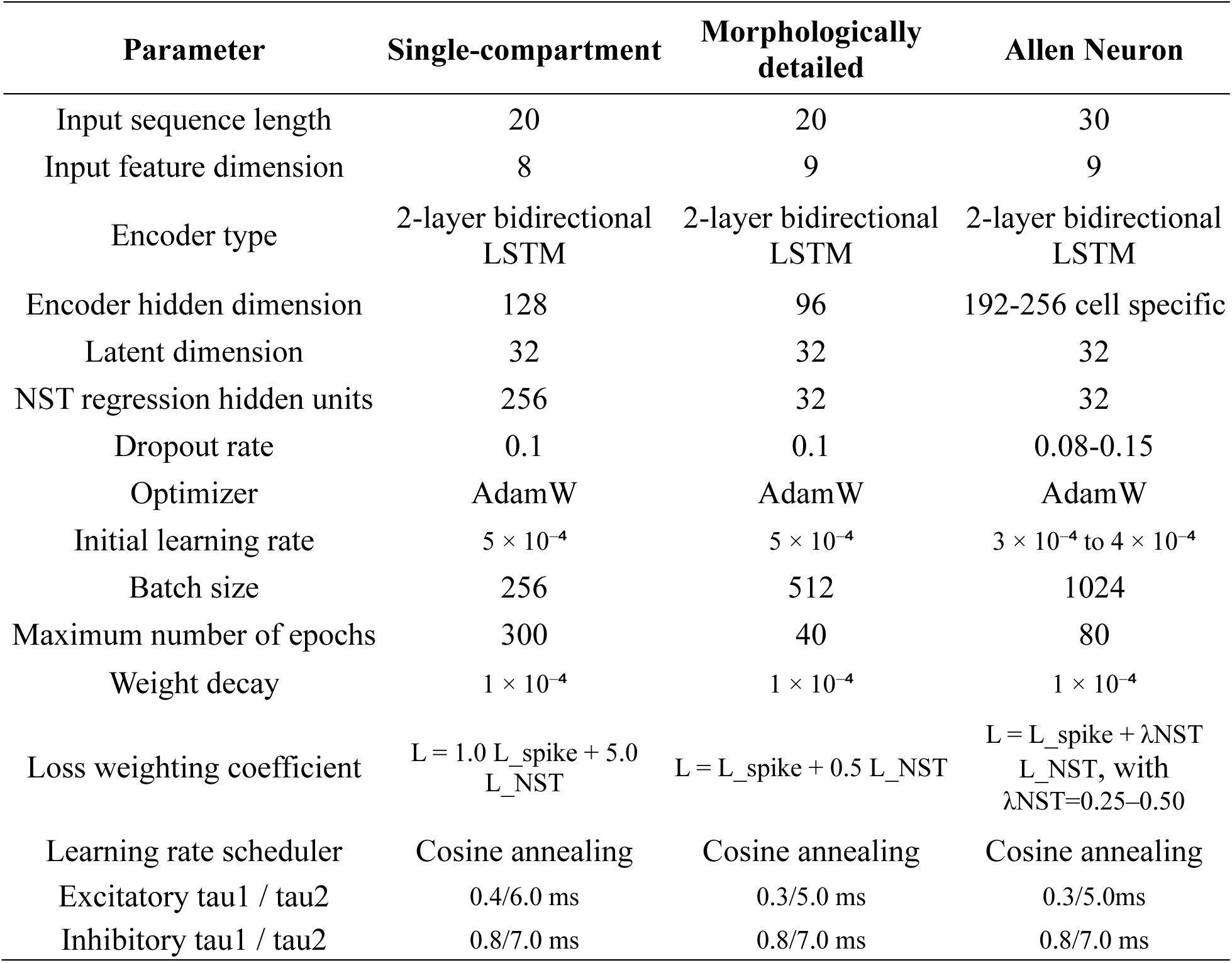
The training hyperparameters and model configuration.

The framework was extended to multicompartment neuron models with procedurally generated dendritic morphologies. These morphologies were constructed by progressively introducing dendritic branches based on a pyramidal neuron cell to obtain models with increasing numbers of synaptic input sites [28]. In these models, synaptic events could arrive at different spatial locations across the neuronal morphology, requiring the model to account for both the temporal and spatial organization of synaptic inputs. We first considered two fixed synaptic input locations and successively increased the number of possible locations to 4, 8, 16, and 32. The framework was further applied to 6 biophysically detailed models (Allen Neuron ID 472352327, 472421285, 472447460, 473561729, 473862496, 329322394) from the Allen Cell type database [6].

For the Hodgkin-Huxley single compartment model, one million independent simulation trials were generated. Each trial contained 50 synaptic stimulus events, with inter-event intervals sampled from an exponential distribution with a mean of 4 ms. Excitatory and inhibitory synaptic weights were fixed at 0.0001 and 0.00015 µS, respectively. To address class imbalance, negative samples were randomly downsampled to obtain a dataset containing approximately 40% positive and 60% negative trials, which was divided into training, validation, and test sets.

Separate datasets were generated for five fixed neuronal configurations containing 2, 4, 8, 16, and 32 synaptic input sites. Each trial contained exactly 20 synaptic events. Excitatory and inhibitory event identities were assigned probabilistically according to randomly sampled nominal input intervals, while synaptic locations were uniformly selected from the available sites. For each configuration, a base set of 1 million trials was divided into training, validation, and test sets at an 80:10:10 ratio, and an additional 2 million independently generated trials were added to the training set only. No class resampling was applied.

Six biophysically detailed Allen neuron models were evaluated using a cell-specific training framework. Each neuron contained 16 fixed dendritic synaptic sites, which were maintained across all simulation trials. The same fixed-count, 20-event stimulation protocol was used as for the morphologically detailed neurons, with cell-specific baseline synaptic weights. For each cell, a base set of 1 million trials was divided into training, validation, and test sets at an 80:10:10 ratio, and an additional 2 million independently generated trials were added to the training set only. Additional training samples were generated from continuous 2,000 ms NEURON simulations driven by excitatory and inhibitory Poisson input, with input rates and synaptic weights fixed same as the trials. At each input event, the complete simulation state was saved, and the simulation was continued for 20 ms without further input to determine whether, and when, the neuron spiked. The saved state was then restored and the continuous simulation resumed. Each run yielded approximately 350 samples, giving approximately 3.3 million additional training samples per cell. Validation and threshold calibration used standard trials only, and different random seeds were used to generate training and evaluation data. No class balancing was applied.

Ground-truth spikes were identified from when the somatic membrane-potential crossed −10 mV from below in all models. Trials were labeled positive if at least one spike occurred within the 20 ms observation window following the final input event. Next-spike timing was defined as the latency between the final event and the first subsequent spike within this window. Timing regression was evaluated only for spike-positive trials. Training, validation, and test sets were generated from independent simulation trials, and classification thresholds were selected using validation data.

### 2.2 Event-based input representation

Neuronal stimulus inputs were represented by a sequence of *K* recent events,

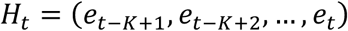

where each event was encoded by its arrival-time offset relative to the last stimulus arrival time (raw and normalized), type (excitatory, inhibitory, or spike), and contextual information (cumulative excitatory/inhibitory/spike fractions, time difference from last excitatory event, and time difference from last event of any kind). For morphologically detailed models, the event representation additionally included the corresponding synaptic input location. For single compartment and multicompartment Hodgkin-Huxley simulations, we used *K* = 20; for the models from the Allen Cell Types database we used *K* = 30 as those had mechanisms with longer time constants.

### 2.3 Neural network architecture

We separately employed two recurrent neural network architectures, bidirectional long short-term memory (BiLSTM) [29] and bidirectional gated recurrent unit (BiGRU) [19,20], to encode the temporal dependencies within recent synaptic-event histories. We compared their ability to represent event-driven neuronal dynamics. At each prediction step, the recurrent encoder processed the event history *H_t_*, defined in Section 2.2, and generated a 32-dimensional latent representation *H_t_*. Both recurrent architectures employed two bidirectional layers with the number of hidden units chosen per neuron model as specified in Table 1.

Two prediction heads within a multi-task learning architecture used this shared latent representation. The classification head estimated the probability of spike occurrence; the regression head predicted the interval between the current reference event and the next action potential (the next-spike time, NST). The NST regression head contained two residual blocks with hidden units as specified in Table 1.

The classification and regression objectives were optimized jointly using a weighted multi-task loss:

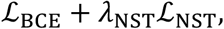

where ℒ_BCE_ denotes binary cross-entropy loss for spike occurrence and ℒ_NST_ denotes mean absolute error in next-spike timing, evaluated only for spike-positive samples. The relative weighting *λ*_NST_ was chosen per cell type as in Table 1.

### 2.4 Model training

Models were trained using AdamW with cosine learning-rate annealing. Training performance was monitored using an independent validation set of 100,000 trials. After each epoch, the classification threshold was calibrated on this validation set to maximize the F1 score. The checkpoint achieving the highest validation F1 score was sustained for subsequent evaluation, and training was stopped if the validation F1 failed to improve for eight consecutive epochs. Following joint training, the NST regression head was fine-tuned while the recurrent encoder and classification head remained frozen. Detailed training hyperparameters and model configurations are summarized in Table 1.

Spike-occurrence prediction was evaluated using the F1 score and the area under the receiver operating characteristic curve (ROC AUC). Next-spike timing accuracy was quantified using mean absolute error (MAE) because it directly measures average spike timing error in milliseconds without disproportionately penalizing large errors, unlike MSE.

### 2.5 Event-driven sustained simulation

To evaluate the framework under sustained synaptic stimulation, we implemented an event-driven inference procedure using a rolling history of the *K* most recent events. At initialization, missing history entries were padded with the earliest observed synaptic event, including its excitatory/inhibitory identity and input site, and shifting its timestamp 100 ms into the past. Neuron spikes are considered a third type of input during the sustained activity.

Upon arrival of each synaptic event at time *t_k_*, the history was updated and passed to the recurrent encoder to predict spike occurrence and next-spike timing. A tentative spike was scheduled when the predicted spike score exceeded or equaled 0.9 and the predicted delay fell within the 20 ms prediction horizon. If another event arrived before the scheduled spike, the pending prediction was replaced or cancelled following re-evaluation of the updated event history. Otherwise, the spike was confirmed and incorporated into subsequent predictions.

The surrogate simulation was executed independently in Python using ONNX Runtime for CPU inference [24]. Chronologically sorted events were processed using a single pending-spike timestamp and NEURON event scheduler. A minimum interspike interval of 3 ms was picked as a computational safeguard to prevent duplicate spike emissions arising from closely spaced predictions which are precluded by the neuron’s absolute refractory period.

Reference Hodgkin-Huxley simulations were performed separately in NEURON using its default fixed integration step of 0.025 ms. Synaptic inputs were modeled using Exp2Syn conductances with rise (decay) time constants of 0.4 (6.0) ms for excitation and 0.8 (7.0) ms for inhibition, reversal potentials of 0 and −80 mV, and weights of 0.0001 µS and 0.00015 µS, respectively. Spikes were detected by upward membrane-voltage crossings of −10 mV.

Sustained simulations were driven by independent excitatory and inhibitory Poisson event streams at 200 Hz and approximately 66.7 Hz, respectively. Identical input-event realizations were supplied to the reference and surrogate models over 40,000 ms. Predicted and reference spikes were matched greedily and one-to-one within a 1 ms tolerance. Unmatched reference and predicted spikes were counted as misses and false positives, respectively, while timing error was calculated as the signed difference between matched spike times.

Performance was compared with an event-based Hodgkin-Huxley (EB) baseline and a leaky integrate-and-fire baseline. The EB baseline model started from rest, integrated the differential equation model, applying the observed recent stimuli in order, and observing a 20 ms window beyond the final stimuli to detect spike presence or absence; this computationally intensive approach provides an approximate baseline for measuring the information present in the stimuli sequence but is not optimal as during a simulation, a neuron would not have been at rest before the recent stimuli. The leaky integrate-and-fire baseline was implemented in NEURON and optimized through a 9,360-combination grid search maximizing spike-train F1 score on a separate 40,000 ms fitting simulation. The selected parameters were a 20 ms decay time constant, a 12 ms refractory period, and input weights of +0.3 for each excitatory event and −0.3 for each inhibitory event. These parameters were evaluated without refitting on an independent 40,000 ms simulation.

### 2.6 Computational performance benchmarking

Computational performance was evaluated by comparing biophysical simulations in NEURON with event-driven ML surrogates deployed using ONNX Runtime 1.23.2 on an Intel Xeon Gold 6458Q CPU. An NVIDIA A40 GPU was used for model training, but it was not involved in the computational performance evaluation. All benchmarks used a single numerical thread, with NEURON simulations performed using its default fixed-step integration (Δ*t* = 0.025 ms) and ML inference executed sequentially with a batch size of one. Both implementations received identical excitatory and inhibitory Poisson input streams, with nominal rates of 200 and 66.7 Hz, respectively.

For NEURON, wall-clock runtime included numerical integration and spike detection, whereas ML timing included event-history updates, feature preprocessing, ONNX inference, and spike scheduling. Reported runtimes reflect steady-state simulation time and exclude one-time setup costs (model/checkpoint loading, ONNX session creation, cell construction, and initialization). Population benchmarks used a shared simulation clock for NEURON and sequential inference for ML, without inter-neuronal connections.

Incremental peak CPU memory consumption was measured in separate processes as the difference between peak resident set size (RSS) and baseline RSS, with peak memory monitored through Linux process statistics. Computational speedup was calculated as the ratio of mean NEURON runtime to mean ML runtime.

### 2.7 Data and Code Availability

The simulation data, trained ML models, and associated analysis code are being prepared for public release. Model code is available at https://modeldb.science/2041706 with a read-access code of “li-event-based” until publication. Upon publication, the datasets and trained models will be deposited in Zenodo.

## 3. Results

### 3.1 Accurate prediction of individual neuron model

For the single-compartment neuron model, our event-driven framework was trained on around 266,860 simulation trials and evaluated on an independent test set containing approximately 50,037 trials. On the independent test set, the model achieved an F1 score of 0.99, a ROC AUC of 0.99, and a next-spike-timing mean absolute error of 0.0495 ms, approximately twice the default time step (0.025 ms) in NEURON. Fig 2A shows a representative trial in which a spike occurred, whereas Fig 2B shows a trial in which no spike occurred.

**Fig 2.**
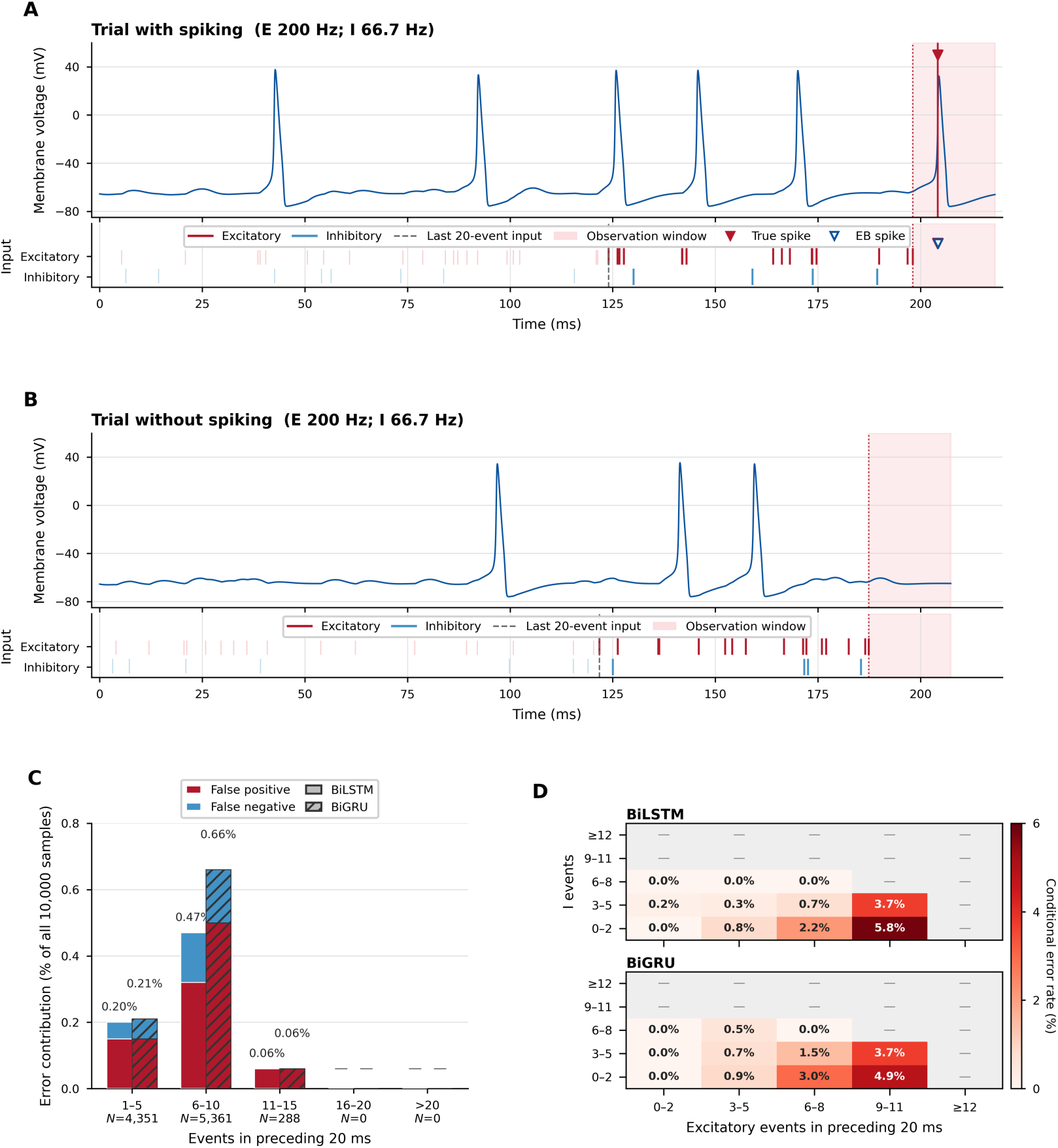
Single-point Hodgkin-Huxley neuron predictions. **(A)** Representative trial with an emitted spike. Simulated membrane potential trace (*V_m_*, blue line, top) of a single-point Hodgkin-Huxley (HH) neuron receiving 36 excitatory (*E*, red raster, bottom) and 12 inhibitory (*I*, blue raster, bottom) synaptic inputs. The 20 ms observation window preceding prediction target is shaded in light red. The true next-spike time (NST = 6.05 ms, solid red downward triangle) and event-based (EB) model prediction (NST = 6.10 ms, open blue downward triangle) match within 0.05 ms. *V_m_* Representative silent trial (Trial 0). **(B)** Trajectory and input rasters 33E+11I for a trial in which no spike was emitted within the 20 ms observation window. **(C)** Input-event count dependence of error rates. False positive (red bars) and false negative (blue bars) error rates stratified by the total number of synaptic events occurring in the preceding 20 ms. **(D)** E/I event-count error heatmap. Error percentage mapped across combinations of recent excitatory (horizontal axis) and inhibitory (vertical axis) input event counts within the 20 ms window. Heatmap cells with *n* < 10 are masked. Peak error (5.8%) occurs under high-density input regimes.

We examined the distribution of false-positive (FP) and false-negative (FN) predictions across different synaptic input conditions and neuronal activity states. Prediction errors exhibited a strongly structured distribution, with elevated error rates under high synaptic-event density, specific combinations of recent excitatory and inhibitory input, and intermediate-confidence predictions near the spike-classification boundary.

Prediction errors were dependent on the temporal density of incoming synaptic events. When samples were grouped according to the number of excitatory and inhibitory events occurring within the preceding 20 ms, most errors were concentrated in the 6–10 event group, which also contained the largest number of samples (N = 5,361; Fig 2C). This group contributed 0.47% and 0.66% error rates of all test samples for the <u>Bi</u>LSTM and <u>Bi</u>GRU models, respectively, compared with approximately 0.20% in the 1–5 event group and 0.06% in the 11–15 event group. False-positive predictions accounted for the majority of errors in both event groups.

To further characterize the influence of excitatory and inhibitory inputs, we examined conditional error rates across different combinations of recent E/I event counts (Fig 2D). Both <u>Bi</u>LSTM and <u>Bi</u>GRU models exhibited relatively low error rates across most input combinations. The elevated errors were concentrated in specific regions of the E/I input space. Higher error rates were observed under strong recent excitatory input (9–11 events) with relatively few inhibitory events (0–2), while additional increases occurred under other combinations of excitatory and inhibitory activity. Together with the E/I analysis, this result indicates that the remaining classification errors occur depending on both recent event density and the relative distribution of excitatory and inhibitory inputs.

We next investigated whether the framework could be generalized from a single-compartment neuron to morphologically detailed neuron models with multiple spatial compartments where synaptic inputs arriving at different dendritic locations to contribute differently to somatic spike generation. We initially considered a simplified morphological configuration containing two fixed synaptic input locations for excitatory and inhibitory events, respectively, and subsequently increased the number of synaptic input locations to 4, 8, 16, and 32. Separate models were trained for each configuration using one million simulation trials. As shown in Table 2, despite the substantial increase in input dimensionality and spatial complexity, the models maintained relatively high spike-classification performance, with ROC AUC values remaining around 0.99 across the tested configurations, demonstrating that the event-driven framework can be extended to neurons in which spike generation depends on the integration of spatially distributed synaptic inputs.

**Table 2.** Individual spike prediction. Single-spike classification metrics across model configurations. Prediction performance evaluated using Accuracy, Precision, Recall, F1 score, and ROC AUC across 100,000 independent trials per site count. Model architectures span single-point HH neurons, multi-compartmental morphological models with 2, 4, 8, 16, and 32 sites, as well as six cell-specific Allen Institute biophysical neuron models.

| **Neuron model** | **Accuracy** | **Precision** | **Recall** | **F1 score** | **ROC–AUC** | **MAE** |
|---|---|---|---|---|---|---|
| *Single-compartment neuron* |  |  |  |  |  |  |
| Single-compartment | 0.996 | 0.991 | 0.998 | 0.994 | 0.999 | 0.0495 ms |
| *Morphologically detailed neurons* |  |  |  |  |  |  |
| 2 sites | 0.988 | 0.974 | 0.986 | 0.98 | 0.999 | 0.1327 ms |
| 4 sites | 0.985 | 0.973 | 0.984 | 0.978 | 0.998 | 0.1533 ms |
| 8 sites | 0.985 | 0.976 | 0.969 | 0.973 | 0.998 | 0.1737 ms |
| 16 sites | 0.982 | 0.959 | 0.969 | 0.965 | 0.998 | 0.2305 ms |
| 32 sites | 0.976 | 0.946 | 0.944 | 0.945 | 0.997 | 0.2874 ms |
| *Allen neurons* |  |  |  |  |  |  |
| 472352327 | 0.985 | 0.949 | 0.971 | 0.96 | 0.999 | 0.4467 ms |
| 473561729 | 0.985 | 0.937 | 0.94 | 0.939 | 0.998 | 0.3073 ms |
| 472421285 | 0.991 | 0.943 | 0.939 | 0.941 | 0.999 | 0.4089 ms |
| 473862496 | 0.979 | 0.935 | 0.962 | 0.948 | 0.997 | 0.4682 ms |
| 472447460 | 0.991 | 0.961 | 0.973 | 0.967 | 0.999 | 0.3541 ms |
| 329322394 | 0.977 | 0.954 | 0.957 | 0.955 | 0.997 | 0.5871 ms |

We further evaluated the framework across six distinct Allen Institute biophysical neuron models from their Cell Types database. Despite the substantially increased morphological and biophysical complexity of the Allen neuron models, spike prediction remained strong, with a ROC AUC of approximately 0.98,an accuracy of approximately 0.94, precision of approximately 0.95, and F1 score of approximately 0.95. These results suggest that the framework can still capture spike-generation rules across substantially richer neuronal dynamics.

### 3.2 ML performance under sustained activity

Although single-trial spike prediction provides an important measure of model accuracy, high performance on isolated events does not necessarily guarantee that prediction errors will remain controlled during sustained neuronal activity. Small errors in spike occurrence or timing may accumulate over time, potentially causing the predicted spike train to successively diverge from the biophysical reference. We therefore evaluated whether our framework could reproduce neuronal spiking behavior continuously over extended simulation periods. For the single compartment neuron, the ML framework maintained high spike-train fidelity during sustained activity. Across the long-duration simulation, the predicted spike train closely followed the ground-truth HH spike sequence, reproducing the majority of reference spikes while generating relatively few missed spikes and false-positive events. An example is shown in Fig 3.

**Fig 3.**
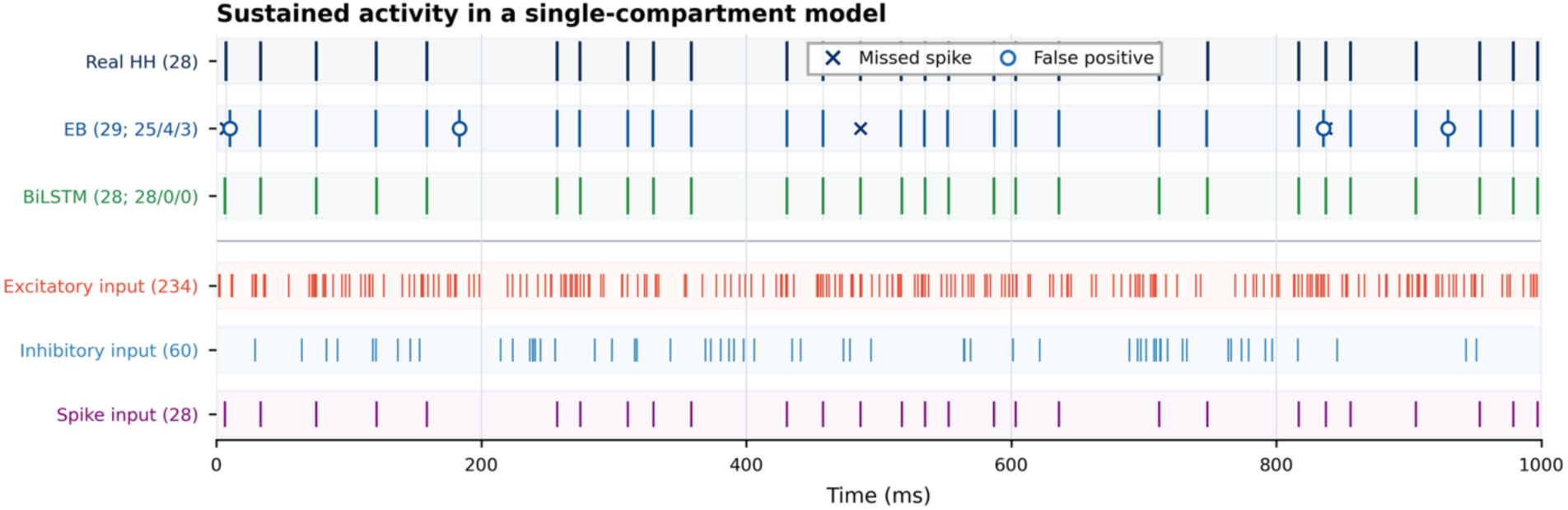
An Example of Sustained spike prediction. Sustained spike prediction over 1,000 ms. Spike raster comparison between ground-truth Real HH (28 spikes, top) and machine learning surrogates over a 1-second simulation: Event-Based (EB; 29 predicted spikes, 27 matched, 2 false positives, 1 missed spike), BiLSTM (28 predicted spikes, 28 matched, 0 false positives, 0 missed) Bottom panels show driving excitatory (234 events, red) and inhibitory (60 events, blue) input rasters.

We compared an integrate-and-fire model, the event-based (EB) baseline, BiLSTM, and BiGRU across ten independent 40,000 ms single-compartment neuron simulations per model (Fig 4). The integrate-and-fire model produced the most spike-detection errors (false positives plus missed spikes), with 1,118.8 ± 31.6 errors per run and an F1 score of 0.328 ± 0.020. The EB baseline substantially reduced the error count to 87.0 ± 9.2 per run and achieved an F1 score of 0.954 ± 0.004. BiLSTM and BiGRU further reduced the error count to 52.1 ± 8.6 and 56.1 ± 9.8 per run, respectively, largely through reductions in false positives. Their corresponding F1 scores were 0.971 ± 0.005 and 0.969 ± 0.006, demonstrating improved spike-train agreement during extended sustained activity. Values are reported as mean ± SD across the ten runs.

**Fig 4.**
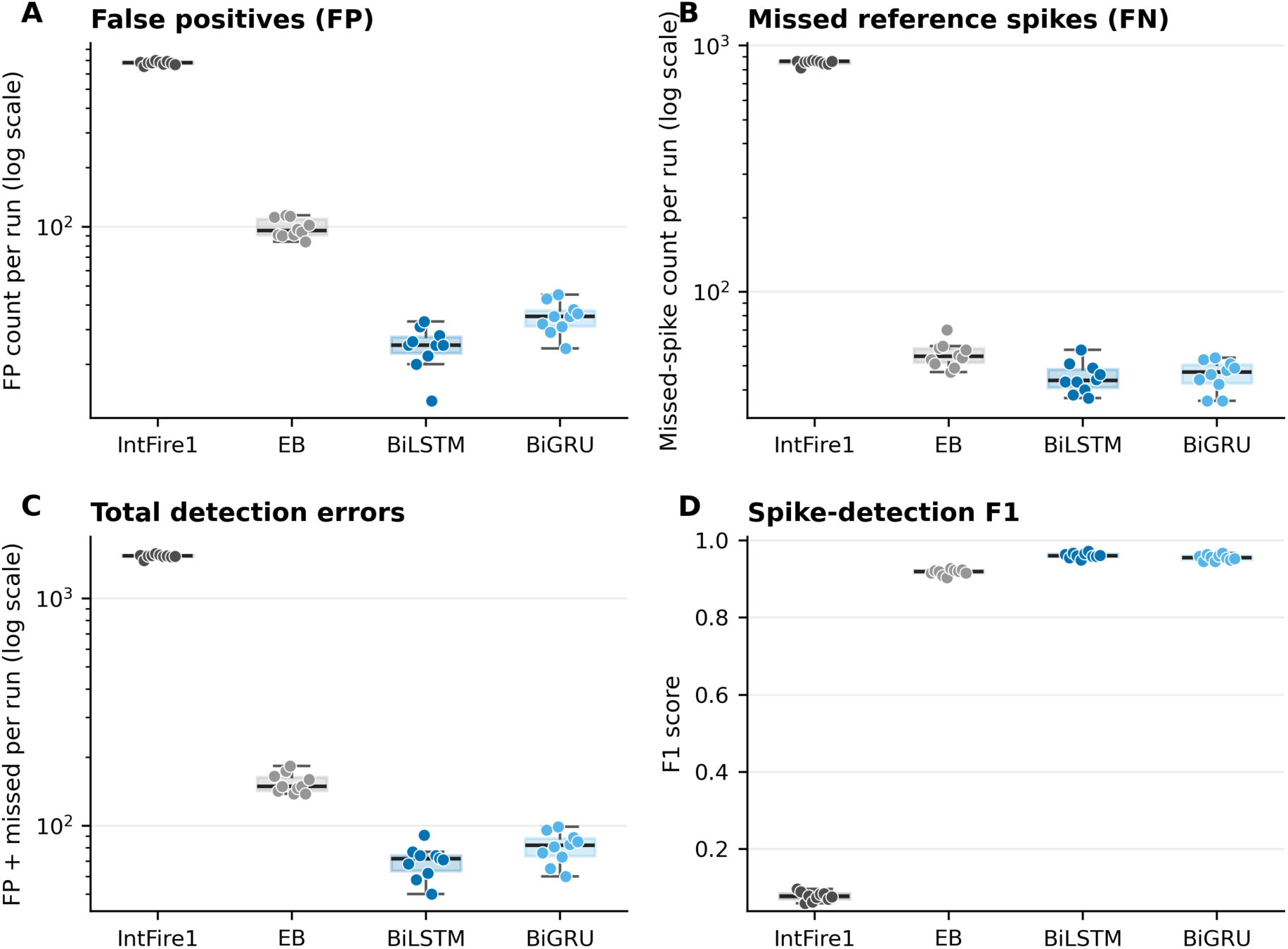
The error distribution of sustained activity performance on single compartment neuron across different models. Comparison of Integrate-and-Fire model, the event-based (EB) baseline, BiLSTM, and BiGRU across repeated simulation runs. **(A)** False-positive (FP) counts per run. **(B)** Missed reference spikes (FN) per run. **(C)** Total spike-detection errors, calculated as FP + FN. **(D)** Spike-detection F1 scores.

We next increased the biophysical complexity of the target system by applying the framework to a morphologically detailed neuron receiving synaptic inputs at multiple spatial locations. Each configuration was evaluated on 10 independent 40,000 ms sustained simulations whose input streams were not used for training or threshold selection. Spike-train F1 scores were 0.975 ± 0.002, 0.981 ± 0.005, 0.975 ± 0.004, 0.979 ± 0.003, and 0.967 ± 0.005 for 2, 4, 8, 16, and 32 sites, respectively (0.976 ± 0.006 over all 50 runs). Mean precision ranged from 0.956 ± 0.008 (32 sites) to 0.987 ± 0.003 (8 sites), and mean recall from 0.963 ± 0.005 (8 sites) to 0.980 ± 0.004 (16 sites). Prediction errors remained sparse, with 48.7 ± 7.2 to 67.6 ± 9.8 errors (false positives plus missed spikes) per 40,000 ms run, and the ratio of predicted to reference firing rate ranged from 0.976 ± 0.003 to 1.023 ± 0.010. As illustrated by the sustained-activity raster comparison for the 32-site morphologically detailed neuron model (Fig 3), the predicted spikes largely aligned with the reference spikes throughout the 40,000 ms simulation, while missed spikes and false-positive events remained comparatively infrequent. Across morphologically detailed neurons with 2–32 input sites (Fig 5), both EB and BiLSTM maintained high spike-prediction precision (approximately 95–99%) and recall (93–99%), substantially outperforming IntFire1 (precision: 30–45%; recall: 25–35%). Both models reproduced firing rates close to the reference HH simulations, with rate ratios generally ranging from 0.95 to 1.03. EB typically produced fewer predicted errors (approximately 13.7 to 67.6 per run) than BiLSTM (approximately 62.5 to 98.6 per run), whereas IntFire1 exhibited 1,315.3–1,710.1 errors per run.

**Fig 5.**
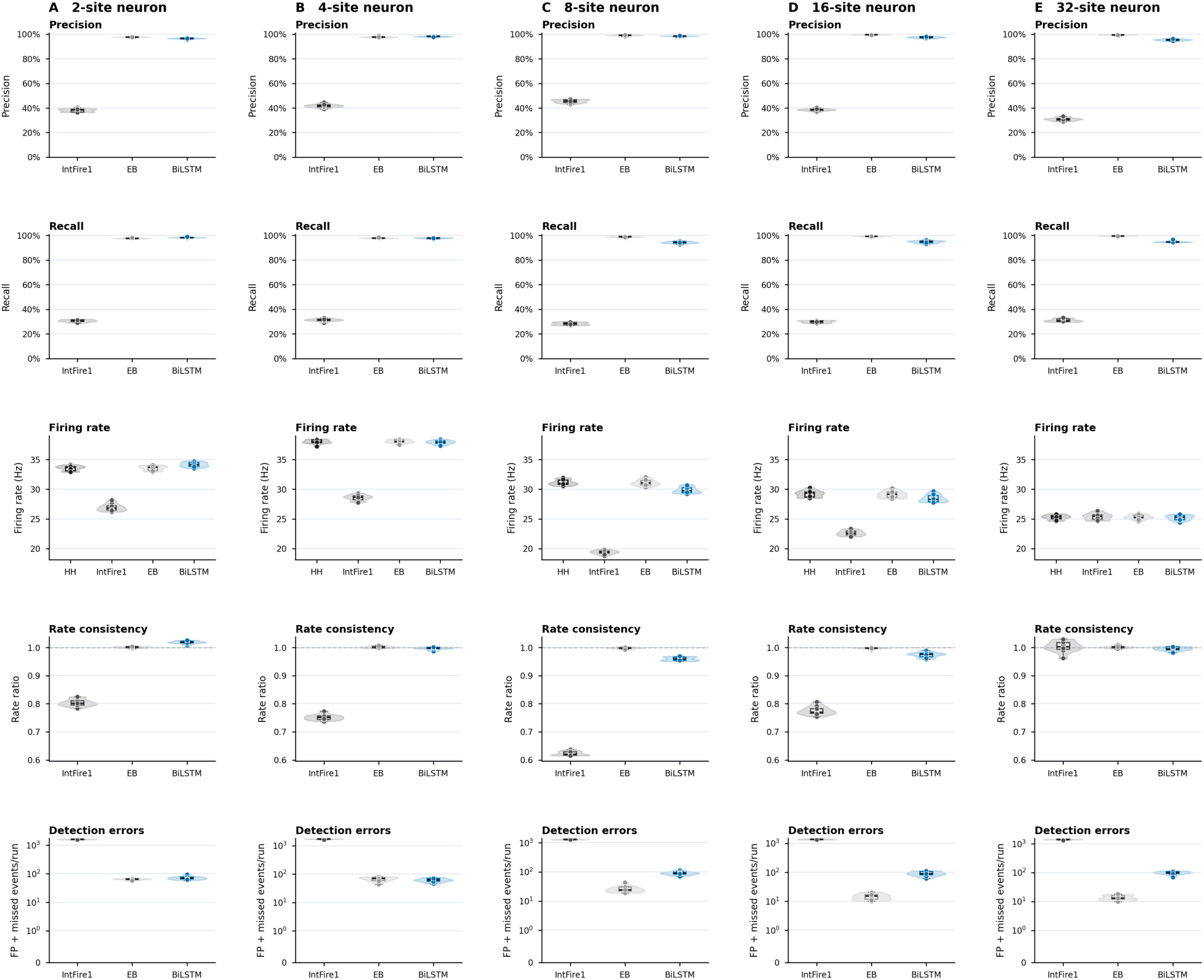
The error distribution of sustained activity performance on morphological detailed neurons across different models. Columns A–E show fixed 2-, 4-, 8-, 16-, and 32-site morphological neurons, respectively. Each row compares IntFire1, the event-based biophysical baseline (EB), and a separately trained BiLSTM across ten independent 40 s simulations. Columns report precision, recall, firing rate, the model-to-HH firing-rate ratio, and total detection errors, defined as false positives plus missed spikes. Within each morphology, all methods received identical excitatory and inhibitory input streams and were evaluated against the same HH spike train using one-to-one spike matching within ±1 ms. Violin plots show run-level distributions, and embedded boxes indicate medians and interquartile ranges.

We also examined whether the modeling strategy could be extended to the substantially more complex Allen Institute neuron models. For each cell, independently trained models were each evaluated on 10 independent 40,000 ms sustained simulations that were not used for training or threshold selection. Spike-train F1 scores were 0.944 ± 0.012 (472352327), 0.927 ± 0.011 (473561729), 0.901 ± 0.025 (472421285), 0.886 ± 0.016 (473862496), 0.799 ± 0.022 (329322394), and 0.654 ± 0.019 (472447460), giving 0.852 ± 0.101 across all six cells. Mean precision ranged from 0.728 ± 0.020 to 0.961 ± 0.011 and mean recall from 0.594 ± 0.019 to 0.928 ± 0.013, with 64.5 ± 15.0 for the best performing cell to 571.9 ± 36.1 errors for the worst performing cell (false positives plus missed spikes) per run.

Despite the relatively small numbers of false-positive and missed spikes observed during sustained activity, spike-level matching alone does not establish whether the surrogate preserves the temporal dynamics of neuronal firing. We next examined whether the surrogate preserved the temporal statistics of neuronal firing by comparing inter-spike interval (ISI) distributions between the predicted and reference spike trains. As shown in Fig 6, For the single-compartment neuron, the predicted ISI distributions closely overlapped with that of the ground-truth Hodgkin-Huxley neuron. The reference neuron exhibited a mean ISI of 42.24 ms and a median ISI of 34.25 ms, compared with 43.09 and 34.83 ms for the BiLSTM model and 42.81 and 34.74 ms for the BiGRU model, respectively. ISI variability was similarly well preserved: the baseline HH simulation had ISI coefficient of variation (CV) of 0.632 while the BiLSTM and BiGRU simulations had ISI CVs of 0.644 and 0.638, respectively.

**Fig 6.**
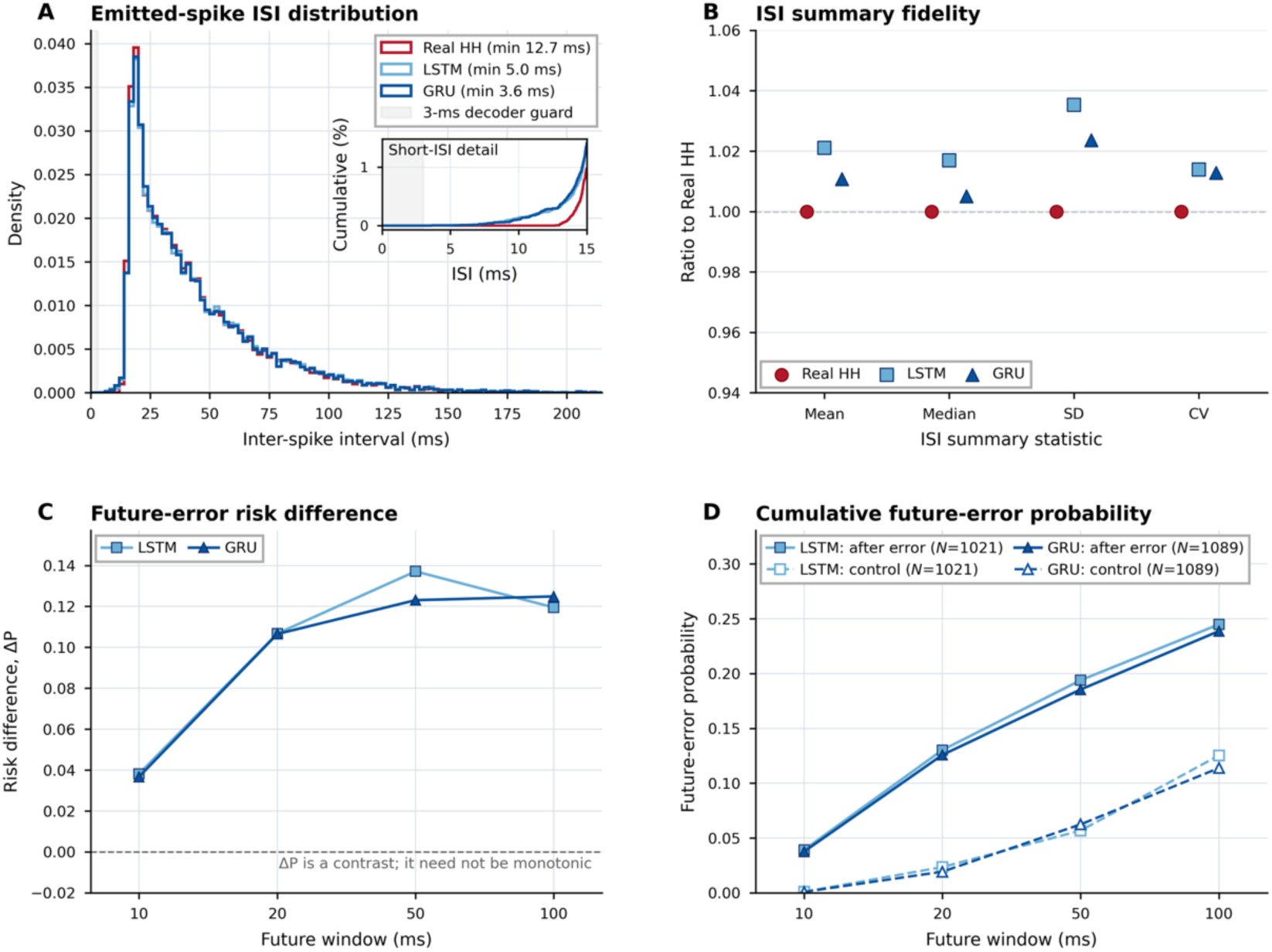
Inter-spike interval dynamics, statistical fidelity, and post-error cascade analysis. **(A)** Emitted-spike ISI distribution. Empirical probability density of inter-spike intervals (ISIs) for Real HH (red outline, minimum ISI = 12.7 ms), BiLSTM (light blue, minimum ISI = 5.0 ms), and BiGRU (dark blue, minimum ISI = 3.6 ms) following a 3 ms decoder guard. Inset shows cumulative density at short ISIs (0--15 ms). **(B)** ISI summary fidelity. Ratio of surrogate model metrics (BiLSTM: light blue squares; BiGRU: dark blue triangles) relative to ground-truth Real HH (red circles, reference = 1.0) for Mean, Median, Standard Deviation (SD), and Coefficient of Variation (CV) of ISIs. Surrogates maintain aggregate statistical ratios within 1.00–1.04 of ground truth. **(C)** Future-error risk difference. Risk difference (Δ*P* = *P*_error∣post-error_ − *P*_error∣control_) as a function of future prediction window (10, 20, 50, 100 ms) for BiLSTM (light blue) and BiGRU (dark blue), showing temporary error propagation following an initial misprediction. **(D)** Cumulative future-error probability. Future-error probability for post-error condition (solid lines; *N* = 1021 for BiLSTM, *N* = 1089 for BiGRU) versus control condition (dashed lines) across future evaluation windows (10--100 ms).

We further investigated whether individual prediction errors could influence subsequent predictions during sustained activity. For each error event, we measured the probability of observing an additional prediction error within the subsequent 10, 20, 50, and 100 ms and compared it with the corresponding probability following a correct prediction. A preceding error was associated with an elevated probability of a subsequent error for both recurrent architectures. The increase in future-error probability ranged from approximately 0.07 to 0.09 for the BiLSTM model and from 0.06 to 0.15 for the BiGRU model across the examined temporal windows. These results indicate that prediction errors exhibit measurable short-timescale temporal clustering, suggesting that an incorrect prediction can transiently alter the evolving event history and increase the susceptibility of subsequent predictions to additional errors. Importantly, however, these locally clustered errors remained relatively sparse across the full sustained simulation and did not result in complete divergence of the predicted spike train from the reference trajectory. Thus, although individual errors can influence subsequent predictions over short temporal intervals, their effects generally remain temporally localized rather than developing into sustained error cascades.

### 3.3 Computational performance of surrogate ML model

We evaluated the computational performance of the event-driven surrogates by comparing their deployed CPU implementation, executed with ONNX Runtime using a single CPU thread, with the corresponding biophysical NEURON simulations as described in Methods.

Wall-clock runtime increased approximately linearly with simulated biological duration from 1 to 100 s for all six neuron configurations (Fig 7A). For the single-compartment neuron, a 10 s simulation required 1.168 ± 0.001 s for HH and 0.230 ± 0.026 s for the ML surrogate, corresponding to a 5.08-fold speedup. This advantage remained approximately constant over longer simulations, reaching 5.01-fold for a 100 s simulation.

**Fig 7.**
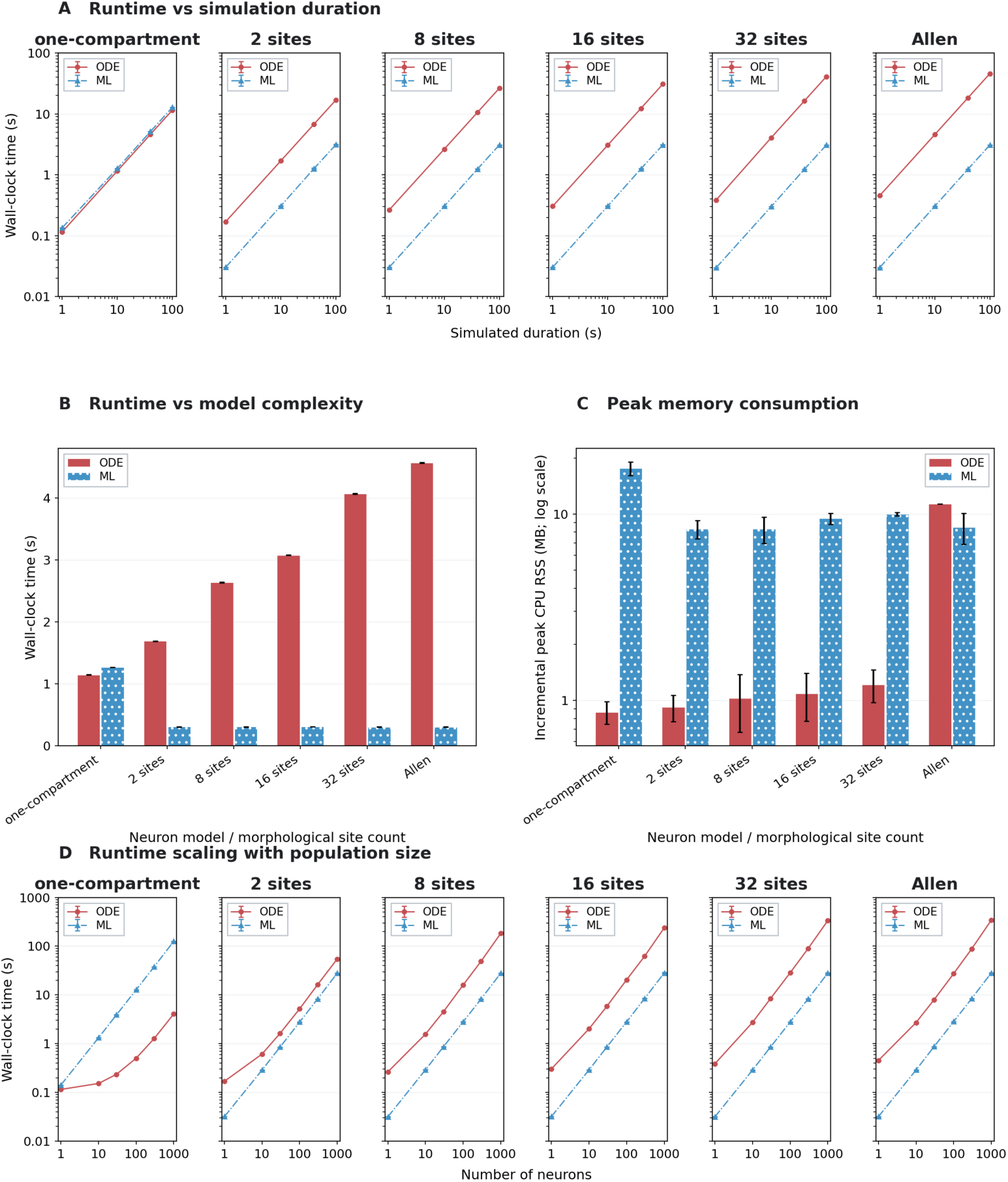
Computational performance, execution wall-clock time, and memory scaling of ML surrogates versus biophysical solvers. **(A)** Runtime vs. simulation duration. Log-log scaling of wall-clock execution time (seconds) against simulated biological duration (1--100 s) for biophysical ODE (ODE red solid lines) versus ML surrogate models (blue dashed lines) across morphological complexities (Point, 2, 8, 16, 32 sites, and Allen cell models). **(B)** Runtime vs. model complexity. Execution wall-clock time for a 10-second simulation across increasing morphological site counts. **(C)** Peak memory consumption. Incremental peak CPU Resident Set Size (RSS in MB, log scale) for ODE (red) and ML (blue) models. **(D)** Runtime scaling with population size. Log-log scaling of wall-clock time against population size (1--1000 neurons) for ODE versus ML surrogates across site configurations

The relative advantage of the ML surrogates generally increased with biophysical model complexity (Fig 7B). For a 10 s simulation, the speedups were 4.31-fold, 7.15-fold, 8.39-fold, and 10.46-fold for the 2-, 8-, 16-, and 32-site morphological configurations, respectively. For an Allen cell model example comprising 142 sections and 392 numerical compartments, the runtime decreased from 4.590 ± 0.005 s with NEURON to 0.370 ± 0.028 s with the surrogate, yielding a 12.40-fold speedup. Across the detailed configurations, surrogate runtimes remained within 0.37–0.40 s, whereas the ODE model runtime increased with morphological and numerical complexity.

Incremental peak CPU memory showed a different pattern (Fig 7C). The ML implementation used approximately 4.85–5.13 MB above baseline across the six configurations, compared with 0.53–0.80 MB for the synthetic HH models and 3.26 MB for the Allen ODE model. Thus, under the measured single-instance deployment protocol, the runtime advantage of the surrogate did not translate into lower incremental memory consumption. We note that the bulk of this memory cost occurs once per cell type not per instance.

Population-size scaling was evaluated from 1 to 1,000 independent neurons (Fig 7D). At *N* = 1000, the ML speedups were 1.60-fold, 4.97-fold, 6.23-fold, 8.85-fold, and 11.66-fold for the 2-, 8-, 16-, and 32-site configurations and the Allen models, respectively. In contrast, the single-compartment surrogate was 4.83-fold faster at *N* = 1 but lost this advantage by *N* = 10; at *N* = 1,000, sequential batch-size-one ML inference required 24.49 ± 1.60 s, compared with 4.058 ± 0.001 s for HH. Overall, these results show that the computational benefit of the surrogate increases with the complexity of the underlying biophysical model, where replacing numerical integration with event-driven inference provides the greatest advantage.

## 4. Discussion

### 4.1. Machine-learning framework quickly reproduces spiking behavior from synaptic events and spiking history

Across multiple biophysical neuron models, our results demonstrate a machine-learning framework that uses a compact representation of state comprised solely of recent stimuli and spike times to quickly reproduce the spiking output of the biophysical models with high fidelity. Only finite event history was required; no information about membrane potentials or ion channel states was necessary. We tested with both single and multi-compartment Hodgkin-Huxley models as well as with models with many ion channels from the Allen Cell Types database. Even for the most complicated models, only a modest amount of training data was necessary (all our tests used no more than approximately 6.1 million training data points) and performance remained high across most Allen neuron models, although one particular model exhibited notably lower predictive accuracy, possibly reflecting longer-timescale dynamics not well captured by the short event history.

Correctness was assessed not just on individual spike predictions but on sustained activity as well, where predictions are no longer independent, as a missed or falsely generated spike can alter the subsequent event history and neuronal state, potentially affecting later predictions and allowing small local errors to accumulate over time. While errors showed short-lived temporal clustering (Fig 6C-D), the sustained activity simulations avoided cumulative error buildup and continued to exhibit good performance through the end of their runs. The occasional extra or omitted spike in sustained simulations partially canceled each other out with average firing rate showing lower error and with the mean, median, and CV of interspike intervals showing high fidelity as well.

Faster model simulation enables the study of larger network models that are closer to the measurable functional outputs of the brain, so accelerated simulation has been explored by many groups. One widespread technique is the use of leaky integrate-and-fire models that offer high compute speed but limited biophysical fidelity making it hard to interpret how to represent a change in biological parameter. GPU computing [25,26] offers speedups for full biophysical models while still computing all the states. The methods of Beniaguev et al [30] and Oláh et al [11] which use machine learning to iteratively predict membrane-potential trajectories are perhaps the most similar to our approach. They predict through continuous time using a fixed temporal grid instead of jumping between synaptic events. Because we focused on events and predicting spike times, we evaluated our predictions against a tight tolerance of 1 ms for spike matching (as opposed to 10 ms in [11]) and achieved a MAE as low as 0.0495 ms for the single compartment neurons.

### 4.2. Limitations

To gain its speed advantage, our model explicitly introduces two main assumptions that are often but not always implicitly assumed in biophysical modeling studies: (1) the response pattern of the neuron is consistent throughout the simulation, and (2) the spike times are the output but the exact membrane potentials are not and do not feedback into the system. In addition, the speed advantage of our method was measured at an overall input rate of 266.7 Hz, but as the prediction is recalculated with each input we expect lower stimuli rates to increase the speedup and higher stimuli rates to decrease it; by contrast, numerical integration runtimes scale with the number of time steps. We did not directly benchmark against previous ML reductions like [30] and [11], as those are aimed at the related but distinct problem of predicting membrane potential.

Long timescale dynamics are necessarily omitted by a model that is driven entirely by recent events. We partially address this with the Allen models by using a larger event history (30 events instead of 20), but this is still necessarily finite. Intracellular calcium dynamics and other reaction-diffusion systems can change cellular excitability over the span of seconds or longer [31]. For some questions, it may be possible to write a simple phenomenological model to capture the effects of these dynamics and feed it into an event-based model such as ours as another dimension of input, but this reintroduces continuous time and reduces biological fidelity. Synaptic learning rules offer a similar challenge, however rules like Spike Timing Dependent Plasticity (STDP) can be expressed in an event-based manner and are in-practice often not expressed in high biophysical detail, making the use of synaptic weight as an input dimension more practical both in the modeling framework and in the conceptual framework as no additional simplification is necessary.

The action potential shape (e.g., amplitude and half-width) and propagation velocity are typically highly conserved spike-to-spike however this could potentially change in certain pathological situations (e.g., disruption to ionic homeostasis). As before, in some cases one could fit a phenomenological model, but this case is largely outside of the scope of this class of models as it depends on long-term changes and on the membrane potential timeseries.

In practice, for a large class of modeling studies, the spike raster or metrics derived from it is the main output. Should individual neuron membrane time courses be needed, prior work [18] has demonstrated that membrane potential time series can be approximated after-the-fact on a per-cell basis from stimuli and spike timings. If the membrane potentials or other state variables of all cells are needed, the implicit decoupling of this approach may offer some parallelization advantages to running a full simulation but any benefit would have to be balanced against the additional complexity of doing a two-phase simulation process. Even for complicated metrics, the full membrane dynamics may not be necessary; e.g., local field potentials can be estimated with passive models from the morphology and synaptic events. Models incorporating dynamics that directly couple neuron states together during simulation (e.g., gap junctions and ephaptic coupling) are likely to continue requiring conventional simulation.

### 4.3. Future directions

In the long term, we hope to develop techniques to incorporate neuron models with high biophysical fidelity into large network scale models in a way that is computationally tractable. While the work here provides a strong starting point, we discuss three next steps to make such work more credible, more computationally efficient, and more closely tied to the biology.

We focused in this study on error introduced at the single cell level, but with 86 billion neurons in the brain [32] network simulations involve large numbers of interacting neurons and thus errors introduced in one neuron could propagate to others. Error propagation is partly damped by the relatively low contribution of any individual pre-synaptic cell to the post-synaptic cell’s firing determination as each output is driven by many synaptic inputs. Improving each individual cell’s predictions will help but will require further work to develop a rigorous theory of how to control cellular error; there is no simple analog in our model to the theory of how increasing spatial and temporal resolution helps improve accuracy in differential equation models. How the errors propagate and interact at the network population level is highly dependent on the details of the network architecture being considered; brain regions with high degrees of recurrent connections will likely be more sensitive than those driven primarily by external stimuli. At the network level, we would not expect exact spike identity but network-level metrics (e.g., synchrony, burstiness, firing rate) may be more robust. A direct test would be to construct both the ML-reduction and ODE version of a network model of interest and examine population level metrics; spike prediction errors would be deemed acceptable as long as the network metrics remained relatively unchanged. For this study, our training metrics focused on single spike prediction accuracy, but when specific network metrics are known as priorities, those could be improved by incorporating them as part of a fine-tuning training step.

The heterogeneity within the brain poses another challenge to computational tractability of using our modeling framework at scale. No interesting network is made up of only one cell type, and even within a cell type there can be substantial variation in morphology, ion-channel composition, receptor expression, membrane properties, and synaptic integration. To accommodate this variation, the spike embeddings could be paired with biophysical feature vectors with the training data coming from not just one neuron model with one set of parameters but from families of neuron models, with the ultimate test being a similar but out-of-set model. A natural starting point is models differing in only synaptic weights or a single parameter, however we note that the Allen Cell Types Database models used in this study provide a natural next step because they share a common model framework (a limited subset of ion channels) with different biophysical parameters. An alternative approach to reduce model training time for families of neurons would be to reuse the embedding to the latent representation or even the lower levels of the MLP and fine-tune for cell specific variation. That approach is a more direct extension of the current work but would require more memory than one shared model that embeds the variability between the cells as features.

The ultimate test of a machine-learned approach to neural dynamics is its alignment with wet lab measurements, not with other computational models. On the one hand, this approach has great potential because it in principle allows us to be directly data driven instead of creating and fitting a differential equation-based model. Even well fit mechanistic models often lose the natural variability found in real cells. With wet lab experiments, however, we rarely control or even know the exact stimuli patterns and locations and are generally unable to run large numbers of experiments on a single cell. The latter could be mitigated by testing on many cells of the same type, although the implications of cell-to-cell variability would need to be quantified. For the former, the algorithm must be extended to train from observational data rather than from specific short experiments. With the short experiments used in this study, we stop providing stimuli so we know if each tested input pattern will cause the neuron to fire an action potential. With the observational approach, we only know what did happen; e.g., maybe the neuron would have fired a moment later, but it got an extra input before it had the chance to. While more statistically challenging, this approach enables the use of existing experimental datasets and can be validated with neuron models before applying it to experimental data. Conversely, a well-fit ML model may allow inferring information about stimuli locations from timing and response observations.

## 5. Conclusion

This study demonstrated a practical method for predicting the spiking output of biophysically detailed neuron models from recent stimuli and spike history without integrating differential equations, achieving high spike-level and spike-train fidelity. Our approach effectively exchanges memory, in the form of storing a machine-learning model, for a faster run-time, with speedup dependent on the complexity of the underlying biophysical model and the stimuli frequency. Allen Cell Types Database models exhibited lower spike prediction quality than simpler models using our reduction, even when using a longer history of stimuli, likely reflecting their dependency on mechanisms with longer-timescales. How the new types of errors introduced by our approach affect network simulation and specific network measurements and how well the approach can be generalized to incorporate cellular heterogeneity remains to be tested and represent major next steps toward using these approaches at scale to provide biophysically consistent spike times in large networks.

## Acknowledgments

We thank the Yale Center for Research Computing for guidance and use of the research computing infrastructure, specifically the Misha cluster. We thank Evan Cudone and other members of the lab for valuable feedback as this model was developed. Research reported in this publication was supported by the National Institute of Neurological Disorders and Stroke of the National Institutes of Health under grant number R01NS011613. A total of 100% of the project is financed with federal funds. The content is solely the responsibility of the authors and does not necessarily represent the official views of the National Institutes of Health.

## References

1. Dura-Bernal S, Herrera B, Lupascu C, Marsh BM, Gandolfi D, Marasco A, et al. Large-Scale Mechanistic Models of Brain Circuits with Biophysically and Morphologically Detailed Neurons. J Neurosci. 2024;44: e1236242024. doi:10.1523/JNEUROSCI.1236-24.2024

2. Markram H, Muller E, Ramaswamy S, Reimann MW, Abdellah M, Sanchez CA, et al. Reconstruction and Simulation of Neocortical Microcircuitry. Cell. 2015;163: 456–492. doi:10.1016/j.cell.2015.09.029

3. Reimann MW, Anastassiou CA, Perin R, Hill SL, Markram H, Koch C. A Biophysically Detailed Model of Neocortical Local Field Potentials Predicts the Critical Role of Active Membrane Currents. Neuron. 2013;79: 375–390. doi:10.1016/j.neuron.2013.05.023

4. Poirazi P, Papoutsi A. Illuminating dendritic function with computational models. Nat Rev Neurosci. 2020;21: 303–321. doi:10.1038/s41583-020-0301-7

5. Hay E, Hill S, Schürmann F, Markram H, Segev I. Models of Neocortical Layer 5b Pyramidal Cells Capturing a Wide Range of Dendritic and Perisomatic Active Properties. Graham LJ, editor. PLoS Comput Biol. 2011;7: e1002107. doi:10.1371/journal.pcbi.1002107

6. Gouwens NW, Berg J, Feng D, Sorensen SA, Zeng H, Hawrylycz MJ, et al. Systematic generation of biophysically detailed models for diverse cortical neuron types. Nat Commun. 2018;9: 710. doi:10.1038/s41467-017-02718-3

7. Poirazi P, Brannon T, Mel BW. Pyramidal Neuron as Two-Layer Neural Network. Neuron. 2003;37: 989–999. doi:10.1016/S0896-6273(03)00149-1

8. Aberra AS, Peterchev AV, Grill WM. Biophysically realistic neuron models for simulation of cortical stimulation. J Neural Eng. 2018;15: 066023. doi:10.1088/1741-2552/aadbb1

9. Rathour RK, Kaphzan H. Dendritic effects of tDCS insights from a morphologically realistic model neuron. iScience. 2024;27: 109230. doi:10.1016/j.isci.2024.109230

10. Lemaire L, Desroches M, Krupa M, Pizzamiglio L, Scalmani P, Mantegazza M. Modeling NaV1.1/SCN1A sodium channel mutations in a microcircuit with realistic ion concentration dynamics suggests differential GABAergic mechanisms leading to hyperexcitability in epilepsy and hemiplegic migraine. Taylor PN, editor. PLoS Comput Biol. 2021;17: e1009239. doi:10.1371/journal.pcbi.1009239

11. Oláh VJ, Pedersen NP, Rowan MJ. Ultrafast simulation of large-scale neocortical microcircuitry with biophysically realistic neurons. Bhalla US, Gold JI, Davison AP, editors. eLife. 2022;11: e79535. doi:10.7554/eLife.79535

12. Hines ML, Carnevale NT. The NEURON Simulation Environment. Neural Computation. 1997;9: 1179–1209. doi:10.1162/neco.1997.9.6.1179

13. Hodgkin AL, Huxley AF. A quantitative description of membrane current and its application to conduction and excitation in nerve. The Journal of Physiology. 1952;117: 500–544. doi:10.1113/jphysiol.1952.sp004764

14. Izhikevich EM. Simple model of spiking neurons. IEEE Trans Neural Netw. 2003;14: 1569–1572. doi:10.1109/TNN.2003.820440

15. Naud R, Marcille N, Clopath C, Gerstner W. Firing patterns in the adaptive exponential integrate-and-fire model. Biol Cybern. 2008;99: 335–347. doi:10.1007/s00422-008-0264-7

16. Brette R, Rudolph M, Carnevale T, Hines M, Beeman D, Bower JM, et al. Simulation of networks of spiking neurons: A review of tools and strategies. J Comput Neurosci. 2007;23: 349–398. doi:10.1007/s10827-007-0038-6

17. Fourcaud-Trocmé N, Hansel D, Van Vreeswijk C, Brunel N. How Spike Generation Mechanisms Determine the Neuronal Response to Fluctuating Inputs. J Neurosci. 2003;23: 11628–11640. doi:10.1523/JNEUROSCI.23-37-11628.2003

18. Cudone E, Lower AM, McDougal RA. Reproducibility of biophysical in silico neuron states and spikes from event-based partial histories. PLoS Comput Biol. 2023;19: e1011548. doi:10.1371/journal.pcbi.1011548

19. Chung J, Gulcehre C, Cho K, Bengio Y. Empirical Evaluation of Gated Recurrent Neural Networks on Sequence Modeling. arXiv; 2014. doi:10.48550/arXiv.1412.3555

20. Cho K, Merrienboer B van, Bahdanau D, Bengio Y. On the Properties of Neural Machine Translation: Encoder-Decoder Approaches. arXiv; 2014. doi:10.48550/arXiv.1409.1259

21. Awile O, Kumbhar P, Cornu N, Dura-Bernal S, King JG, Lupton O, et al. Modernizing the NEURON Simulator for Sustainability, Portability, and Performance. Front Neuroinform. 2022;16: 884046. doi:10.3389/fninf.2022.884046

22. Paszke A, Gross S, Massa F, Lerer A, Bradbury J, Chanan G, et al. Pytorch: An imperative style, high-performance deep learning library. Advances in neural information processing systems. 2019;32.

23. ONNX: Open Neural Network Exchange [Internet]. GitHub; 2026 [cited 2026 Nov 28]. Available from: https://github.com/onnx/onnx

24. ONNX Runtime developers. ONNX Runtime [Internet]. Version 1.23.2. 2026 [cited 2026 Nov 28]. Available from: https://onnxruntime.ai/

25. Harris CR, Millman KJ, Van Der Walt SJ, Gommers R, Virtanen P, Cournapeau D, et al. Array programming with NumPy. Nature. 2020;585: 357–362. doi:10.1038/s41586-020-2649-2

26. The pandas development team. pandas-dev/pandas: Pandas. Zenodo; 2026. doi:10.5281/ZENODO.3509134

27. Virtanen P, Gommers R, Oliphant TE, Haberland M, Reddy T, Cournapeau D, et al. SciPy 1.0: fundamental algorithms for scientific computing in Python. Nat Methods. 2020;17: 261–272. doi:10.1038/s41592-019-0686-2

28. Cuntz H, Forstner F, Borst A, Häusser M. One Rule to Grow Them All: A General Theory of Neuronal Branching and Its Practical Application. Morrison A, editor. PLoS Comput Biol. 2010;6: e1000877. doi:10.1371/journal.pcbi.1000877

29. Graves A, Schmidhuber J. Framewise phoneme classification with bidirectional LSTM and other neural network architectures. Neural Networks. 2005;18: 602–610. doi:10.1016/j.neunet.2005.06.042

30. Beniaguev D, Segev I, London M. Single cortical neurons as deep artificial neural networks. Neuron. 2021;109: 2727–2739.e3. doi:10.1016/j.neuron.2021.07.002

31. Nelson AB, Krispel CM, Sekirnjak C, Du Lac S. Long-Lasting Increases in Intrinsic Excitability Triggered by Inhibition. Neuron. 2003;40: 609–620. doi:10.1016/S0896-6273(03)00641-X

32. Herculano-Houzel S. The remarkable, yet not extraordinary, human brain as a scaled-up primate brain and its associated cost. Proc Natl Acad Sci USA. 2012;109: 10661–10668. doi:10.1073/pnas.1201895109

